# ROI Protein Browser: from tissue regions of interest to publication-ready spatial omics figures

**DOI:** 10.64898/2026.12.12.773555

**Authors:** Bianca Ribeiro de Souza, Erik Gomez-Cardona, Jehan Nazri, Maryam Aletaha, Haniyeh Ghaffari-Nazari, Mahlegha Ghavami, Chinten James Lim, Gregor S. D. Reid, Philipp F. Lange

## Abstract

**Summary:** Spatial omics studies measure regions of interest (ROIs), from compartments to single cells in a tissue. Visualizing these measurements back in their tissue context enables deeper interpretation. Available visualization solutions generally require programming, complex setup or lack functionality and do not generate publication-ready figures. ROI Protein Browser is a user-friendly, coding-free web application that overlays any ROI-based spatial data onto tissue images to generate fully customizable, high-quality figures. High-content data can be filtered by optional feature metadata (e.g., p-values, log2FC), with the same style maintained across multiple features for batch export. We applied ROI Protein Browser to visualize datasets generated using Deep Visual Proteomics, immunofluorescence-guided phosphoproteomics, and spot-level spatial transcriptomics.

**Availability and implementation:** ROI Protein Browser is deployed and freely available at proteinbrowser.langelab.org. Source code (MIT license): github.com/LangeLab/roiprotbrowser.

## 1 Introduction

Omics studies are now moving away from whole sections or bulk tissue analysis to the interrogation of well-defined regions of interest (ROIs), ranging from small tissue areas to single cells or even subcellular compartments, enabling automation and investigations of more complex biological questions. ROIs can be cut out by laser microdissection (LMD) and analysed by mass spectrometry, as in Deep Visual Proteomics (Mund *et al*. 2022), profiled for RNA on region- or spot-based platforms such as Visium and GeoMx (Ståhl *et al*. 2016, Merritt *et al*. 2020), labelled *in situ* by microscopy-guided photo-biotinylation (Chen *et al*. 2023, Huang *et al*. 2026), scored by a pathologist, or measured by image analysis. ROIs can be annotated programmatically or in a graphical user interface software such as QuPath, a widely used open-source program for image analysis (Bankhead *et al*. 2017), thereby providing researchers with both the original ROI-annotated image and a comprehensive table of ROI-specific measurements for downstream analysis.

To enable interpretation of the high-throughput spatial omics data, it is valuable to bring measurements back to the tissue. Beyond what differential analyses reveal, researchers want to browse through those values against the original image to define which regions show higher or lower abundance for a particular protein, or how multiple features compare across a single section. Visualizing omics data *in situ* enables interpretation of molecular findings alongside tissue features not captured by omics measurements, like histopathology correlations, for deeper contextual insights. In most cases, conducting this analysis requires coding. Python tools such as SpatialData with spatialdata-plot and napari-spatialdata (Marconato *et al*. 2025) and openDVP (Nimo *et al*. 2026), as well as R packages like VoltRon (Manukyan *et al*. 2023) and SpatialOmicsOverlay (Griswold 2026) are built for programmatic analysis. Vitessce (Keller *et al*. 2025) and TissUUmaps (Pielawski *et al*. 2023) are web viewers that often require technical setup for data conversion or installation, and are not designed for customizable, publication-ready figures (Supplementary Table S1). As a result, figure customization and export often involve lengthy turnaround times and reliance on people with programming experience.

Here, we present ROI Protein Browser, a user-friendly, open-source web application that overlays any region-based data table back onto ROIs annotated in QuPath or stored in a SpatialData file. Users can upload files directly in the browser, color-code regions by any feature value, customize figures and labels, and export high-quality, publication-ready figures. The app requires no coding or installation, and works with any ROI-level data, from proteomics to RNAseq and manual scores. Ultimately, ROI Protein Browser promotes an effective division of responsibilities by decoupling upstream data processing from downstream visualization and figure generation aimed for publication.

## 2 Implementation

ROI Protein Browser is an R (R Core Team 2026) Shiny (Chang *et al*. 2026) application built as an R package with golem (Fay *et al*. 2021) and dependencies tracked using renv (Ushey and Wickham 2026). It runs as a public web service, available for free at proteinbrowser.langelab.org, or as a local copy. The source code (MIT license) is on github.com/LangeLab/roiprotbrowser.

For QuPath-integrated workflows, the app takes one data table of any ROI-based measurements (features) and three files exported from QuPath: (1) the image as a copy of the original scanned slide (PNG, JPEG or TIFF, up to 100 million pixels); (2) ROI outlines as GeoJSON; and (3) the project file (recommended) which includes the image and pixel size, for precise ROI overlay and scale bar size adjustment. The feature data must contain one row per ROI and a column per measured feature (numerical or categorical, from any omics) to be displayed. The ROI ID from the feature data table is linked to the GeoJSON file by annotation or class name (case insensitive). We also implemented custom parsers to support uploading of Spectronaut reports for proteomics as feature data. Measurements per ROI calculated in QuPath and stored in the GeoJSON file (e.g., cell count, intensity, and others) can also be used as features. As an alternative to QuPath workflows, the app supports uploading of SpatialData files (Marconato *et al*. 2025), which hold the image, outlines, feature data, and scale. Furthermore, an optional feature metadata table (e.g., with statistical analysis results) can also be uploaded for filtering features while browsing.

Upon data import, each figure is drawn only once with ggplot2 (Wickham 2016) and made interactive with ggiraph (Gohel and Skintzos 2026). Customization of the figure (e.g., feature selection or color changes) sends back to the server only ROIs and legend information. This allows fast processing with recolored maps appearing in under 0.3 s, even for a 94-million-pixel image.

For export, figures can be saved as PNG, TIFF, PDF or SVG at the chosen size and resolution. SVG and PDF files remain editable in drawing programs such as Adobe Illustrator, Affinity Designer, or Inkscape.

To ensure data privacy, uploaded files are not stored and get deleted when a session is closed. At the time of writing this manuscript, test coverage is 95%.

## 3 Features and workflow

The ROI Protein Browser workflow (Fig. 1) involves the following six steps: (1) prepare files and upload; (2) add a feature metadata table (optional); (3) view and browse data on the tissue image; (4) style; (5) export one or more figures; and (6) save the work.

**Figure 1.**
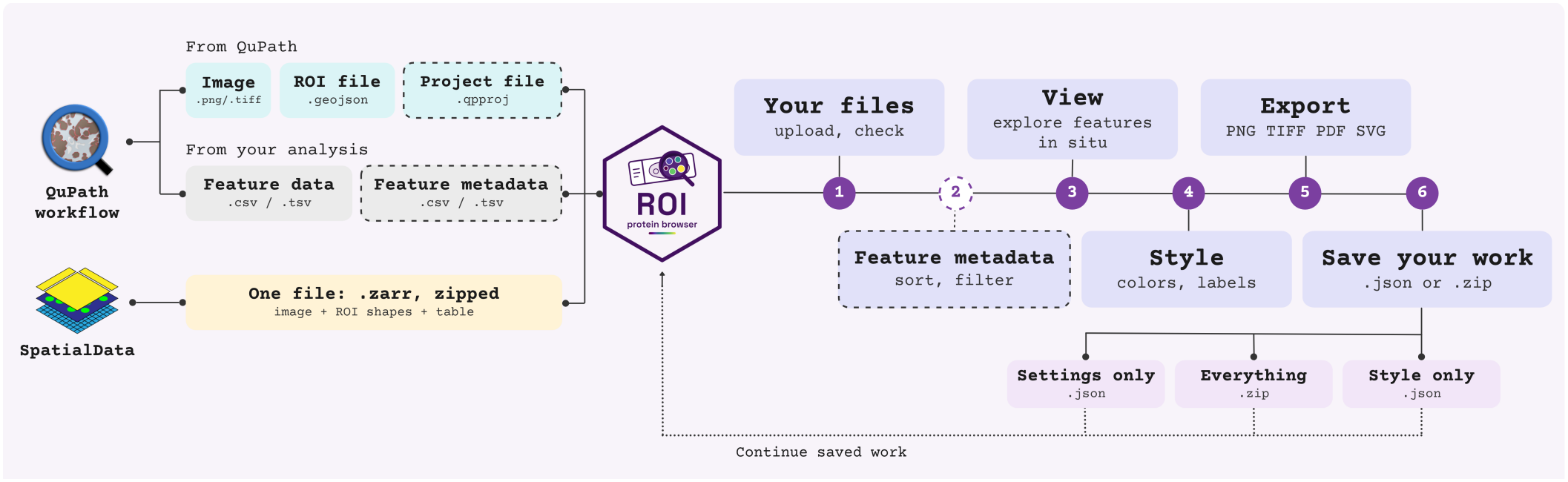
ROI Protein Browser workflow. Inputs can come from QuPath (image, ROI outlines, project file) plus user’s own analysis (feature data and feature metadata), or from one zipped SpatialData file. Dashed boxes are optional.

### Preparing inputs

ROI Protein Browser supports workflows based on both QuPath and SpatialData (Zarr) files. As part of QuPath workflows or programmatically (e.g., in Python or R), users annotate ROIs on an image according to specific experimental designs, for example, to cut selected regions by LMD and perform downstream proteomics, transcriptomics, or other omics. Alternatively, image analysis can measure features per ROI, such as cell counts, or be used for pathology scoring. Subsequently, the ROIs, the image, and the project file are exported from QuPath or saved as a single SpatialData Zarr file. In addition to the feature data containing per-ROI measurements (e.g., protein intensities, normalized transcript counts), users can upload a feature metadata table (e.g., with per-feature p-values or log2 fold changes) which can be used for filtering. Additionally, exported Spectronaut reports at either protein, peptide, precursor or PTM (e.g., phosphosite) level can also be uploaded directly, with no formatting required.

### View

The web application is designed to be user friendly with an accessible interface to enable high-throughput data exploration *in situ* (Fig. 2A). Users can browse among thousands of features within their data table and choose any feature to color the ROIs by, and with color scales reflecting its value. Clicking on an ROI opens a modal with a summary of the top features in that region (highest in that ROI alone or in comparison with all the other ROIs) (Fig. 2B). Users can also select features to display through filtering of any feature metadata available (Fig. 2C). Furthermore, the application allows simultaneous visualization of a second feature as a marker inside an ROI, with a customizable shape, color scale, and legend. This enables the integration and correlation between different datasets, such as proteomics/transcriptomics or proteomics/phosphoproteomics.

**Figure 2.**
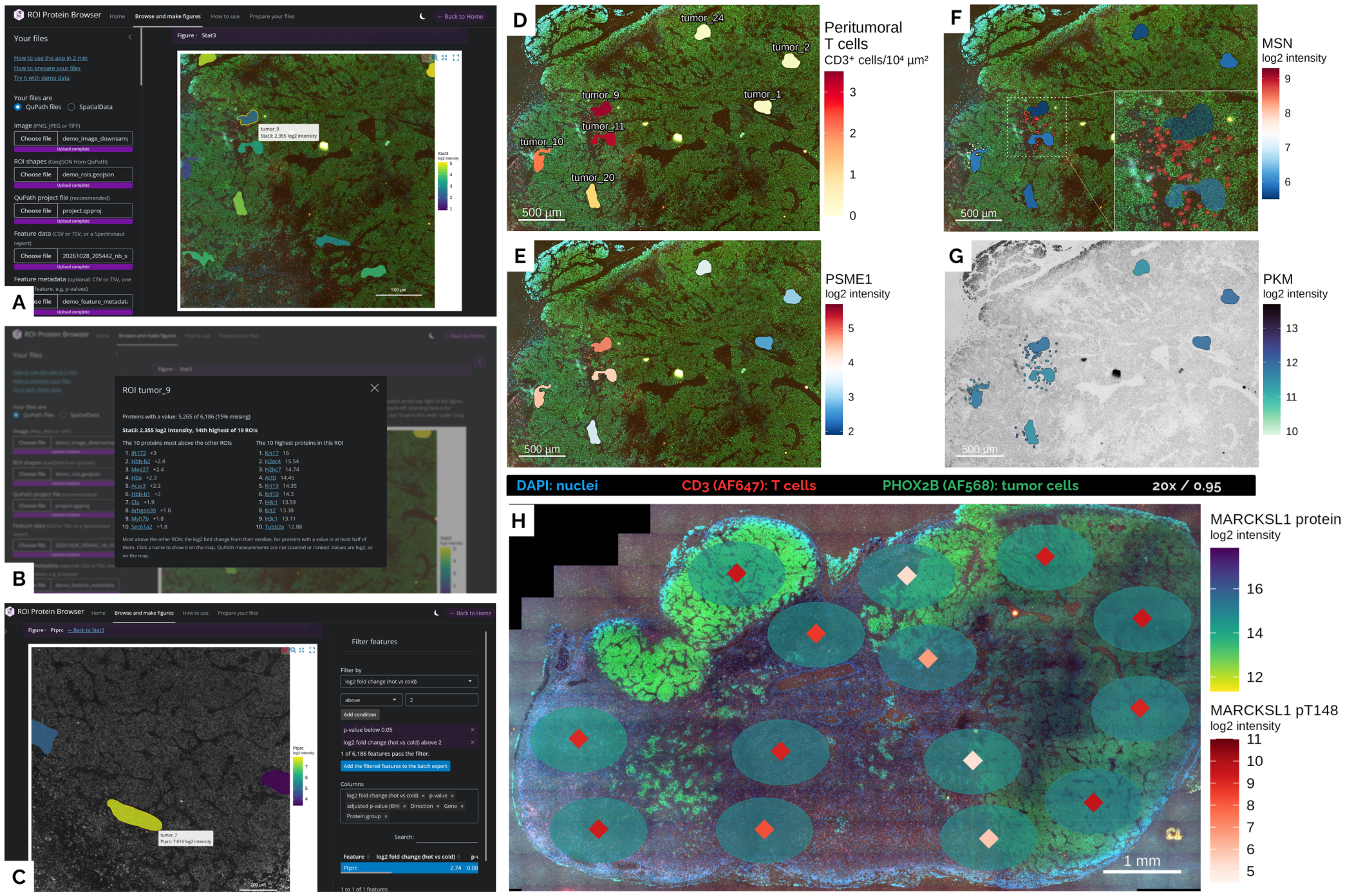
ROI Protein Browser turns spatial omics data into publication-ready figures. (A–C) **The app**. (A) User-friendly interface allows interactive per-ROI exploration. (B) Clicking an ROI lists the highest proteins in that ROI and those most above the other ROIs. (C) “Filter features” allows using feature metadata such as log2 fold change and adjusted p-value for browsing. (D–G) **Neuroblastoma section from a mouse model, with tumor regions and single cells cut by LMD**. ROIs are colored by (D) T-cell density in a 100 μm ring around each tumor region; and by log2 intensities of the proteins (E) PSME1, (F) MSN, and (G) PKM. Opacity and colors of ROIs and the image can be customized. (H) **Global proteomics and phosphoproteomics data of a serial section with stroma, tumor-border and inner-tumor regions**. ROIs are colored by MARCKSL1 protein level with diamonds showing its detected phosphosite T148. Immunofluorescence: DAPI (blue, nuclei), PHOX2B (green, tumor cells), CD3 (red, T cells); 20×/0.95 NA objective. Scale bars: 500 μm (D –G), 1 mm (H).

### Style and export

Images are fully customizable in terms of color, opacity, grayscale, background, outline, and labels. Figures can be exported as PNG or TIFF at a desired resolution (50 to 2,400 dpi) and size (mm), or as PDF or SVG, whose components remain editable in drawing software. The Batch export option exports one figure per feature in a user-defined set using the very same style, wrapped into one ZIP file, ensuring consistency (e.g., for features selected by a filter that are planned for the same figure panel).

### Save and resume

Since no data is stored on the server, the app offers three options for users to resume their previous session. (1) “Settings only” saves a small JSON file containing all settings (including the displayed feature, associated filters, and the name and checksum of each input file), ideally to continue interrupted work on the same image. The user uploads this file under “Continue saved work” and uploads the same files again (the image, ROI outlines and data table, plus the QuPath project file and feature metadata table, if used). (2) “Everything” is an option for working collaboratively with others. The main user can save and share everything as one ZIP file (up to 1.1 GB), including the image, feature data, and style so work can be reopened by another user, or on another computer with no other upload required. (3) “Style only” saves just the style options chosen (colors, fonts, and sizes) in order to be used on other images or data, ensuring consistency of style for different figures.

## 4 Proof of concept: figure generation across three spatial omics types

In order to demonstrate how the app integrates with Deep Visual Proteomics workflows, we used real data from a neuroblastoma section of a mouse model on which immunofluorescence was performed (Supplementary Methods). Tumor ROIs (PHOX2B^+^ cells only) were annotated for LMD, with T-cell densities (number of CD3^+^ cells per 10^4^ μm^2^) within a 100 μm ring around each ROI measured in QuPath. Single CD3^+^ T cells around tumor ROIs were also cut and pooled for downstream proteomics analysis. Files were uploaded into ROI Protein Browser and per-ROI protein levels were visualized within their native tissue context (Fig. 2D-G).

ROI Protein Browser transformed a table of per-ROI values into figures where both spatial patterns and tumor versus immune disparities could be visualized directly on the tissue slide. Heterogeneity of immune infiltration is shown in Fig. 2D, as T-cell density varies across tumor ROIs. PSME1, an immunoproteasome subunit, was higher in the tumor regions where more T cells were in their surroundings, consistent with IFN-γ induction promoted by immune infiltrates (Fig. 2E). To compare cell types, moesin (MSN), a protein abundant in immune cells, clearly separated T cells from the PHOX2B^+^ tumor regions (Fig. 2F). In contrast, PKM varies minimally across all ROIs, which can be explained by its housekeeping role (Fig. 2G).

To exemplify another omics type, ROIs derived from a serial section of the same tumor were laser microdissected to quantify both the global proteome and phosphoproteome (Fig. 2H). Immunofluorescence guided the ROI selection for LMD of three different compartments: stroma, inner tumor, and the stroma-tumor border (Supplementary Methods). Beyond single-feature visualization, the app can also display two features simultaneously using a “Second feature” option, which was leveraged to show both protein and its phosphosite levels on the same ROI. In Fig. 2H, the ROIs are colored by MARCKSL1 protein levels while its phosphosite T148 is shown as a diamond inside each ROI, colored by its level. MARCKSL1 level is uniform across ROIs. In contrast, T148 drops substantially at the tumor border compared to stroma and internal tumor. Lack of MARCKSL1 phosphorylation at its JNK phosphorylation sites (S120, T148 and T183) is associated with increased cell migration (Björkblom *et al*. 2012), which aligns with an invasive phenotype at the tumor border.

To demonstrate broad usability across different omics modalities we also used public spot-level transcriptomics data (10x Genomics Visium) of a mouse brain section (Kleshchevnikov *et al*. 2022) directly from a SpatialData file (Marconato *et al*. 2025) containing the H&E image, 2,987 spots and 31,053 genes measured (Supplementary Fig. S1). Here, the expression of myelin gene *Mbp* was highest in the white matter tracts, consistent with the H&E image.

## 5 Conclusion

ROI Protein Browser enables researchers not only to explore high-throughput spatial datasets on tissue images but also to generate publication-ready figures in a user-friendly and coding-free fashion. Since any per-ROI feature data is supported, the app is omics-agnostic and can be easily integrated into different workflows, from DVP and other LMD-guided omics to image analysis or pathology. Compatibility with SpatialData files also connects the app to other established spatial omics ecosystems, as data can move from Python analysis tools to be explored directly in the app. The different “Save your work” options allow collaborative work, making the process of generating figures easy to share while maintaining consistent formatting and visual style. Future versions of the tool will support multiple images per session, allow changing of channels for multi-channel images, and enable grouping of related features (e.g., multiple phosphosites on the same protein), so users can more easily browse second features for visualization. As a user-friendly tool, ROI Protein Browser enables division of responsibilities, increasing accessibility for complex spatial omics figure generation to the broader research community.

## Acknowledgements

The authors thank the members of the Lange Lab for testing ROI Protein Browser and providing feedback.

## Author contributions

Bianca Ribeiro de Souza (Conceptualization, Data curation, Formal analysis, Investigation, Methodology, Software, Validation, Visualization, Writing—original draft, Writing— review & editing), Erik Gomez-Cardona (Data curation, Formal analysis, Investigation, Methodology, Validation, Visualization, Writing—original draft, Writing—review & editing), Jehan Nazri (Data curation, Investigation, Methodology, Visualization, Resources, Writing—original draft, Writing—review & editing), Maryam Aletaha (Investigation, Resources, Writing—review & editing), Haniyeh Ghaffari-Nazari (Investigation, Resources, Writing—review & editing), Mahlegha Ghavami (Investigation, Resources, Writing —review & editing), Chinten James Lim (Funding acquisition, Resources, Writing—review & editing), Gregor S. D. Reid (Funding acquisition, Resources, Writing—review & editing) and Philipp F. Lange (Conceptualization, Funding acquisition, Supervision, Writing—review & editing)

### Conflict of interest

None declared.

## Funding

This work was supported by the BC Children’s Hospital Foundation, Michael Cuccione Childhood Cancer Foundation, Canadian Institutes of Health Research (CIHR, PJT-169190), Natural Sciences and Engineering Research Council of Canada (NSERC, RGPIN-2018-05645). P.F.L. was supported by the Canada Research Chairs program (CRC-RS 950-230867).

## Data availability

The source code is available at github.com/LangeLab/roiprotbrowser. All the files and saved settings needed to reproduce the figures in this manuscript are provided as Supplementary Data.

## Notes

https://proteinbrowser.langelab.org/

https://github.com/LangeLab/roiprotbrowser

### Competing Interest Statement

The authors have declared no competing interest.

