## Supplementary Material for "ROI Protein Browser: from tissue regions of interest to publication-ready spatial omics figures"

[*]Corresponding author email: philipp.lange@ubc.ca


---

### Supplementary Methods

#### Animal model and tissue

The neuroblastoma tissue came from one immunocompetent TH-MYCN transgene-homozygous (+/+) mouse on a 129 background, from an in-house colony, treated with a single dose anti-GD2 monoclonal antibody 14.G2a (Catalog #BE0318). The tumor was collected, formalin-fixed and paraffin-embedded (FFPE), and sectioned at 5 µm onto polyphenylene sulfide (PPS) membrane slides. All procedures were performed in the animal facility at BC Children's Hospital Research Institute (BCCHR) and approved by the UBC Animal Care Committee (protocol A23-0169).

#### Immunofluorescence staining and imaging

The neuroblastoma sections were stained for PHOX2B (tumor cells), CD3 (T cells) and DAPI (nuclei). The antibodies used included: 1) primary: rat anti-CD3 (clone CD3-12, Abcam ab11089, 1:100) and rabbit anti-PHOX2B (clone EPR14423, Abcam ab183741, 1:100); and 2) secondary: goat anti-rat IgG (H+L) cross-adsorbed, Alexa Fluor 647 (Thermo Fisher A-21247, 1:300) and goat anti-rabbit IgG (H+L) highly cross-adsorbed, Alexa Fluor 568 (Thermo Fisher A-11036, 1:300). Whole sections were imaged on a Zeiss Celldiscoverer 7 microscope with a 20×/0.95 objective (0.225 µm/pixel).

#### Image analysis and ROI annotation

ROIs were annotated on the immunofluorescence image and cut by laser microdissection (LMD), following the Deep Visual Proteomics workflow (Mund *et al.* 2022). Cell detection, classification of $CD3^+$ cells (Alexa Fluor 647 channel, with a random trees object classifier trained on manually labelled cells) and ROI annotation were performed in QuPath v0.7.0 (Bankhead *et al.* 2017). For Fig. 2D-G, tumor ROIs (about 20,000 $µm^2$ each) were drawn in order to contain only $PHOX2B^+$ cells. For each ROI, T-cell density was calculated as the number of $CD3^+$ cells per $10^4$ $µm^2$ within a 100 µm ring extending outwards from the ROI boundaries. Single $CD3^+$ T cells within those rings were annotated separately for collection by LMD. For Fig. 2H, ellipse ROIs of about 800,000 $µm^2$ each were drawn to capture three different compartments: stroma, tumor border, and inner tumor.

For all sections, three calibration points were placed at the centres of pre-cut "T" marks to align QuPath coordinates with the microdissection stage. The regions and measurements were exported as GeoJSON and converted to Leica LMD7 .xml format with the QuPath-to-LMD web app (Nimo *et al.* 2026; https://github.com/CosciaLab/Qupath_to_LMD).

#### Laser microdissection

The .xml files were imported into Leica LMD7 software v.8.5. Tumor ROIs (Fig. 2D–G) and the compartments (stroma, border and inner tumor) ROIs (Fig. 2H) were cut and collected individually into a 96-well plate (one ROI per well). The single $CD3^+$ T cells belonging to the same 100 µm ring were cut individually but pooled at collection into a single well.

ROI-specific LMD settings are described below:

| Settings | Tumor ROIs | Single T-Cell ROIs | Compartment ROIs |
| --- | --- | --- | --- |
| Objective (import/cut) | 20x | 63x | 2.5x |
| Power | 50 | 40 | 50 |
| Aperture | 6 | 1 | 7 |
| Speed | 8 | 5 | 3 |
| Middle pulse count | 2 | 2 | 2 |
| Final pulse | 1 | 1 | 0 |
| Head current | 100% | 80% | 100% |
| Pulse frequency | 804 | 120 | 120 |
| Offset | 110 | 210 | 12 |
| Cut mode | Middle pulse | Middle pulse | Middle pulse |

### Sample preparation for LC-MS analysis

To collect LMD tissue pieces at the bottom of 96-well plate, 160 µl of acetonitrile was added to each well and vacuum dried using Speedvac at 35 °C for 1 h. If not processed immediately, plate was sealed and stored at 4 °C. For lysis, 5 µl of lysis buffer (0.2% n-dodecyl-β-D-maltoside (DDM), 100 mM TEAB, pH 8.5) was added to each sample well, sealed and left to incubate using Thermomixer (Eppendorf) at 96 °C for 1 h, shaking at 300 rpm. Samples were then cooled briefly to room temperature before adding 20 ng of Trypsin/Lys-C per well for digestion at 37 °C for 2.5 h. To quench digestion, 2.5 µl of 0.1% trifluoroacetic acid was added to each well before peptide clean-up. Evotip (Evosep Biosystems) based peptide clean-up was then done as per manufacturer's instructions. Briefly, tips were rinsed with 20 µl of buffer B (0.1% formic acid in acetonitrile) and centrifuged at 800 x g for 1 min. Then, tips were conditioned in isopropanol, equilibrated with 20 µl of buffer A (0.1% formic acid in water) and centrifuged again at 800 x g for 1 min. Digested peptides were loaded and washed three times with 20 µl of buffer A, centrifuging at 800 x g for 1 min each time. Lastly, tips were preserved in 200 µl of buffer A with very brief centrifugation at 800 x g for 10 s. Loaded Evotips were stored at 4 °C before further LC-MS/MS analysis.

For phosphoproteomics, samples were directly processed for protein extraction after LMD without intermediate storage. A slightly modified lysis buffer with lower detergent concentration was added to each well before incubation at 96 °C for two different durations. Following incubation, the plate was centrifuged, sonicated, and cooled to room temperature. Subsequently, 100 ng of trypsin/Lys-C was added to each well for overnight digestion at 37 °C. The following morning, samples were desalted using StageTips prior to phosphopeptide enrichment (Bekker-Jensen *et al.* 2020). The eluted phosphopeptides were subsequently desalted and transferred to a 96-well plate for LC-MS/MS analysis.

### LC-MS/MS analysis

For tumor and single T-cell ROIs (Fig. 2D-G) of the neuroblastoma samples, LC-MS/MS analysis was performed on a Bruker timsTOF Ultra mass spectrometer equipped with CaptiveSpray ion source (Bruker Daltonik) and coupled to an Evosep One LC system in Zoom configuration (Evosep Biosystems). Eluted peptides were separated on an IonOpticks™ Aurora Elite™ CSI (75 µm x 15 cm) column heated to 50 °C over a 32.5-min gradient (WhisperZoom 40SPD). Data-independent acquisition parallel accumulation–serial fragmentation (dia-PASEF) was operated in high-sensitivity mode using 20 dia-PASEF scans, each comprising four ion mobility windows. The acquisition covered an ion mobility range of 0.70–1.25 Vs $cm^{-2}$ and an m/z range of 300–1100, with variable isolation window widths. The capillary voltage was set to 1600 V and collision energy was ramped linearly as a function of ion mobility, from 20 eV at $1/K_0 = 0.6$ Vs $cm^{-2}$ to 65 eV at $1/K_0 = 1.6$ Vs $cm^{-2}$.

Phosphoproteomic analysis and the global proteome of compartment ROIs in the serial section of neuroblastoma (Fig. 2H) were done on a Thermo Orbitrap Astral Zoom mass spectrometer (Thermo Fisher) equipped with an EASY-spray ion source coupled to a VanquishNeo UHPLC (Thermo Fisher). Samples were loaded on an IonOpticks™ Aurora Elite™ XT (75 µm x 15 cm) column heated to 50 °C. Buffer A consisted of 0.1% formic acid in water and buffer B of 80% acetonitrile and 0.1% formic acid. Peptides were eluted at a constant flow rate of 0.3 µl/min over a linear gradient from 0-35% B over 36 mins, 35-53% B for 4 mins, 53-100% B for 2.5 mins, and constant 100% B for 2.5 more minutes. During MS1 full scan, Orbitrap analyzer was set at 240,000 resolution from 380-980 m/z. The Astral analyzer was used for MS2 scans in data-independent acquisition (DIA) mode with isolation windows of 4 Th within scan range of 150-2000 m/z. Peptide fragmentation was performed by higher-energy collision dissociation (HCD) with the energy set at 25%.

### Data processing

Data analysis was performed using Spectronaut (v21.1, Biognosys, Zurich, Switzerland) with a directDIA search against the UniProt Mouse database (UP000000589_reviewed_isoforms 25709 sequences, downloaded on 04/13/2026). For immunofluorescence-stained neuroblastoma global proteome search, BGS Factory default settings were applied. Trypsin/P and Lys-C/P were selected as digestion enzymes, and two missed cleavages were allowed. Acetylation (Protein N-term) and Oxidation (M) were specified as variable modifications. Dynamic MS tolerances were selected for MS1 and MS2 searches, and an FDR cutoff of 0.01 was used for Protein and precursor Q-values. No normalization or imputation were applied for this search.

For phosphoproteomic data, a spectral library was generated in Spectronaut from previously collected scroll phosphoproteome samples and searched against the same Mouse Proteome. MS Tolerances were kept as Dynamic, with FDR cutoffs of 0.01 for peptide, protein and precursor levels. The PTM localization filter was enabled, and a minimum localization filter of 0.75 was selected. Only those peptides carrying a phosphorylation at STY residues were used for Spectral library generation. The data from small tissue sections was processed using a library-based search on Spectronaut. The Standard and PTM BGS Factory reports (default) were exported for protein- and peptide-level information as a feature data for use in the ROI Protein Browser.

### Public transcriptomics data (Supplementary Fig. S1)

The Visium mouse brain data set (Kleshchevnikov *et al.* 2022; ArrayExpress E-MTAB-11114) was downloaded as the "visium" example from the SpatialData example data sets (Marconato *et al.* 2025; CC BY 4.0). It contains the H&E images, the Visium spots, and the gene table for two tissue sections. The zipped .zarr folder was uploaded directly through the app's SpatialData input option. The generated figure shows *Mbp* (myelin basic protein) expression, as log2 counts (pseudo count 1).

References are listed in the main manuscript.

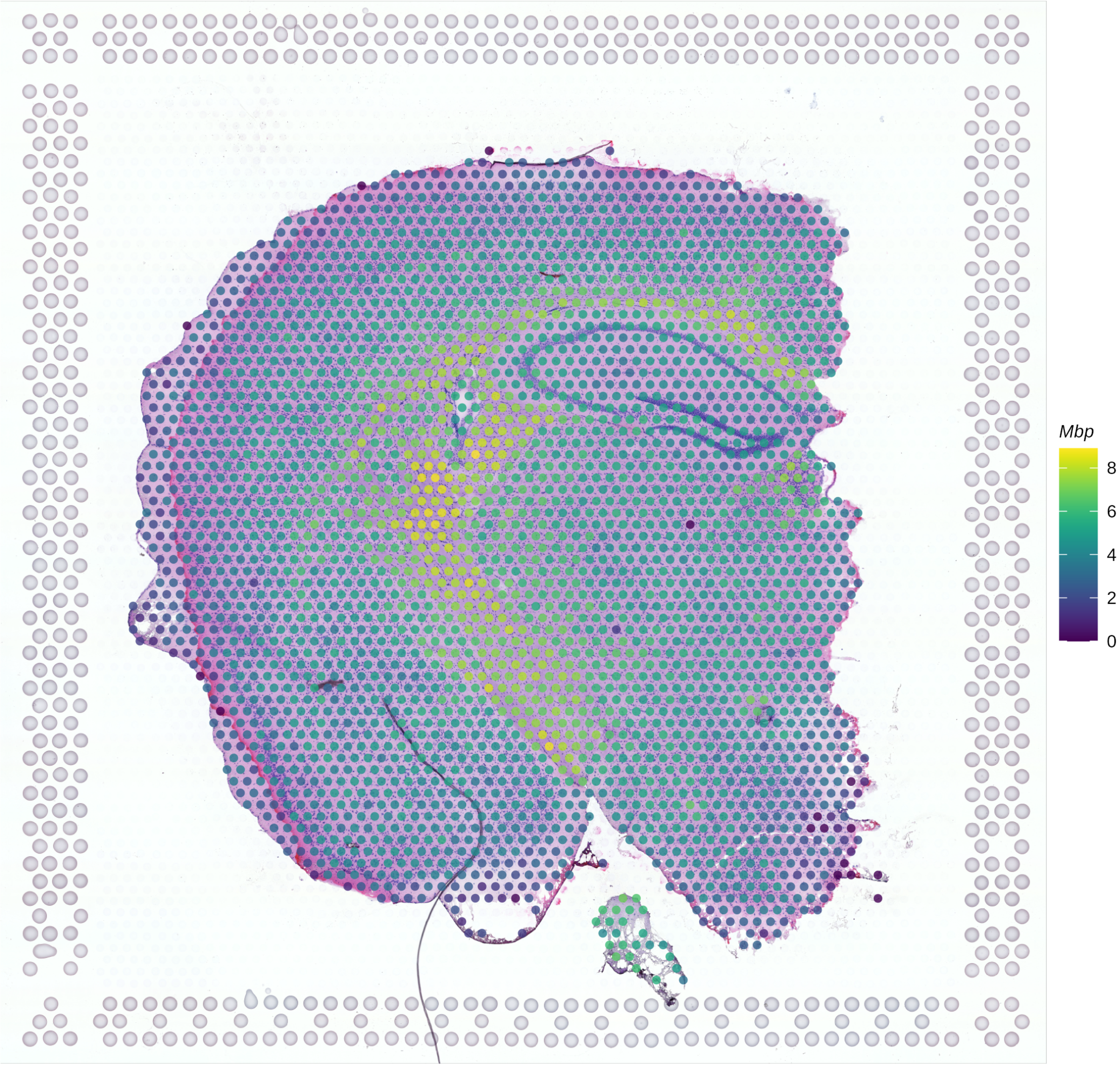


**Supplementary Figure S1. ROI Protein Browser displays spatial transcriptomics data loaded from a SpatialData Zarr file.** A public 10x Genomics Visium mouse brain section (ST8059048; ArrayExpress E-MTAB-11114; Kleshchevnikov *et al.* 2022) was obtained as a SpatialData file from the SpatialData example datasets (Marconato *et al.* 2025) and uploaded to ROI Protein Browser. Each circle is one Visium spot (55 µm diameter; 2,987 spots), drawn over the high-resolution H&E image and colored by *Mbp* (myelin basic protein) expression, shown in log2 scale (pseudo count 1, customizable). *Mbp* expression is highest in white matter tracts and lowest in cell-dense gray matter, such as the cortex and the hippocampal cell layers.

**Supplementary Table S1. Benchmark of ROI Protein Browser and tools that show spatial omics data on tissue images.** Tools are grouped into code-based analysis tools and interactive viewers.

| Tool | Main purpose | Steps to a figure | Works without code | Works without installation | Reads QuPath ROIs | Reads SpatialData | Colors ROIs by feature table | Filters features by metadata | Figure export |
|---|---|---|---|---|---|---|---|---|---|
| **ROI Protein Browser (this work)** | Figures of per-ROI data on the tissue image | Upload files; pick feature; export | Yes | Yes | Yes | Yes | Yes | Yes | Yes |
| **Code-based analysis tools** | | | | | | | | | |
| spatialdata-plot (Marconato *et al.* 2025) | Plotting inside Python analysis code | Write Python code | No | No | Code | Yes | Code | Code | Code |
| openDVP (Nimo *et al.* 2026) | Full Deep Visual Proteomics workflow, from image analysis to proteomics | Write Python code | No | No | Code | Yes | Code | Code | Code |
| VoltRon (Manukyan *et al.* 2023) | Spatial omics analysis and data integration | Write R code | No | No | Code | No | Code | Code | Code |
| SpatialOmicsOverlay (Griswold 2026) | Plotting GeoMx data on its images | Write R code | No | No | No (a) | No | Code (a) | Code | Code |
| **Interactive viewers** | | | | | | | | | |
| napari-spatialdata (Marconato *et al.* 2025) | Exploring and annotating SpatialData in napari | Install; load data; take screenshot | Partly (b) | No | Code | Yes | Yes | No | Screenshot |
| Vitessce (Keller *et al.* 2025) | Interactive exploration of single-cell and spatial data | Convert data with code; open in browser; take screenshot | Partly (c) | Yes | Code | Yes | Yes (c) | Partly (d) | Screenshot |
| TissUUmaps 3 (Pielawski *et al.* 2023) | Interactive viewing of large spatial omics datasets | Install; load files; capture view | Yes | No | Yes | No | No | No | Screenshot |
| TissUUmaps 4 (beta; not yet published) (f) | Interactive viewing of large spatial omics datasets | Load files in browser; no export | Yes | Yes | Partly (e) | Yes | Yes | No | No |

Code = possible only by writing Python or R code. Screenshot = a capture of the current view, without figure styling or vector export. ROI Protein Browser exports PNG and TIFF (chosen size and dpi), editable PDF and SVG, and batches of figures.

(a) GeoMx data only. (b) Opened with a command or from Python. (c) Runs in the browser, but data must first be converted to its formats (AnnData, SpatialData, OME-TIFF), usually with code. (d) p-value and fold change only, stored in advance in its own format. (e) Only GeoJSON exported as a FeatureCollection; ROIs linked to the table by one property, with exact matching. (f) Tested from https://github.com/TissUUmaps/TissUUmaps4, accessed 3 December 2026.
